# Multimodal Assessment of Pulmonary Fibrosis in a Murine Model of Respiratory Syncytial Virus Infection Using Micro-CT and Multiphoton/Second-Harmonic Generation Microscopy

**DOI:** 10.64898/2026.12.11.773317

**Authors:** Teodora Ivanciuc, Lorenzo F. Ochoa, Igor Patrikeev, Paula Villarreal, Massoud Motamedi, Heather L. Stevenson, Gracie Vargas, Antonella Casola, Roberto P. Garofalo

**Affiliations:** Department of Pediatrics, University of Texas Medical Branch, Galveston, TX, USA; Department of Neurobiology, University of Texas Medical Branch, Galveston, TX, USA; Picower Institute for Learning and Memory, Massachusetts Institute of Technology, Cambridge, MA 02139, USA; Department of Brain and Cognitive Sciences, Massachusetts Institute of Technology, Cambridge, MA 02139, USA; Department of Ophthalmology & Visual Sciences, University of Texas Medical Branch, Galveston, TX, USA; Department of Pathology, University of Texas Medical Branch, Galveston, TX, USA; Department of Microbiology and Immunology, University of Texas Medical Branch, Galveston, TX, USA; Institute for Human Infections and Immunity, University of Texas Medical Branch, Galveston, TX, USA; Center for Lung Disease Inflammation and Remodeling (LUDIR), The University of Texas Medical Branch, Galveston, TX, USA

**Keywords:** RSV, airway remodeling, lung injury, micro-CT, collagen, and second harmonic generation microscopy

## Abstract

**Rationale:** Respiratory Syncytial Virus (RSV) is a leading cause of respiratory infections in both infants and adults. Pulmonary fibrosis, marked by worsening respiratory symptoms, is a progressive, untreatable disease that causes lung tissue scarring and stiffness. Micro-computed tomography (micro-CT) is increasingly utilized to study lung injury in animal models.

**Objectives:** This study was designed to longitudinally capture the progression of lung disease in a mouse model of RSV infection.

**Methods:** BALB/c mice were infected with the RSV long strain or phosphate-buffered saline (PBS) as a control. Micro-CT lung imaging was performed on both RSV-infected and PBS-treated mice every 7 days over a 4-week period post-infection. Lung tissues were collected for collagen visualization and quantification using multiphoton microscopy (MPM) and second harmonic generation microscopy (SHGM), alongside histopathological analysis with Masson trichrome staining and hydroxyproline assays.

**Results:** RSV-infected mice showed significantly more weight loss than PBS controls, peaking at ∼21% by day 3 and returning to baseline by day 28. Micro-CT and histogram analysis revealed sustained airway remodeling, with increased lung density and volume - features consistent with collagen deposition. Lung optical clearing combined with MPM/SHGM imaging showed a marked rise in whole-lung collagen content from 5.4% in controls to 15.5% in RSV-infected mice at day 7 (∼183% increase), persisting through day 28 (15.9% vs. 4%, ∼298% increase). These results were corroborated by Masson trichrome staining, which demonstrated a ∼277% increase in collagen at day 28, closely aligning with MPM/SHGM data. Hydroxyproline assays further confirmed elevated collagen at both time points, supporting ongoing collagen accumulation and RSV-induced pulmonary fibrosis.

**Conclusion:** The overall results of this study provide new insights into RSV-induced lung injury and collagen deposition in mice, indicating the development of fibrosis.

## Introduction

Respiratory tract infections represent a major global public health challenge, disproportionately impacting vulnerable groups such as children, older adults, and individuals with compromised immune systems (1, 2). RNA viruses - including respiratory syncytial virus (RSV), influenza viruses, and coronaviruses - are leading causes of severe respiratory illness. In particular, RSV, influenza A viruses (IAVs), and severe acute respiratory syndrome coronavirus 2 (SARS-CoV-2) continue to pose serious worldwide health threats due to their ability to cause recurrent epidemics and significant morbidity (3, 4).

Pulmonary fibrosis is a chronic, debilitating lung disease characterized by progressive scarring of the lung parenchyma, driven by recurrent alveolar epithelial injury and dysregulated tissue repair (1, 5–7). Although its precise pathophysiology is not fully understood, several factors, including genetic susceptibility, environmental exposures, cigarette smoking, and viral infections, contribute to disease development. In particular, respiratory viruses promote fibrotic remodeling through multiple mechanisms, such as direct epithelial injury, aberrant immune responses, excessive extracellular matrix deposition, and impaired tissue resolution. While IAV, SARS-CoV-2, and RSV are well recognized for their links to lung fibrosis (2, 8, 9), other viruses such as cytomegalovirus, avian influenza, and Middle East respiratory syndrome coronavirus (MERS-CoV) have also been associated with prolonged pulmonary damage and an elevated risk of fibrosis beyond the acute phase of infection (10). A deeper understanding of how viral infections interact with fibrotic pathways is critical for developing effective preventive and therapeutic strategies.

High-resolution computed tomography (HRCT) is a key tool in the multidisciplinary evaluation of lung diseases. It is widely used in clinical settings to diagnose and monitor conditions such as pulmonary emphysema, fibrosis, smoking-related injury, sarcoidosis, acute respiratory distress syndrome (ARDS), chronic obstructive pulmonary disease (COPD), and acute lung injury (ALI) (11–17). In the context of viral pneumonia, Gasparetto et al. analyzed CT scans from 20 patients with RSV pneumonia following bone marrow transplantation and identified common features, including centrilobular nodules, consolidation, ground-glass opacities, and bronchial wall thickening (18). Similarly, Syha et al. reported that while human metapneumovirus (hMPV) infection in immunocompromised patients was associated with asymmetrical CT abnormalities, RSV pneumonia typically presented with more symmetrical, bilateral infiltrates (19). More recently, Polverino et al. analyzed HRCT scans from 39 participants in the Tucson Children’s Respiratory Study and found that lower respiratory tract illnesses in early childhood were associated with persistent structural lung changes into adulthood (9). Extending these imaging approaches, Bompoti et al. reviewed the clinical applications of micro-computed tomography (micro-CT) in tissue-based pulmonary diagnostics, analyzing 37 out of 570 candidate studies to examine normal lung morphology (n=9), disease-related changes such as COPD, cystic fibrosis (n=21), and lung cancer lesions (n=4) or transplantation-related alterations (n=3) (20).

While animal models cannot fully replicate the complexity of human pulmonary diseases, they remain essential for investigating disease mechanisms and advancing drug development. In pulmonary fibrosis models, traditional methods such as histopathological scoring and biochemical assays (21, 22) require sacrificing animals at set time points, limiting longitudinal assessment within the same cohort. Recently, micro-CT has emerged as a valuable, non-invasive imaging modality for evaluating lung disease in animal models (23–30). Its high reproducibility, accessibility, and spatial resolution enable dynamic monitoring of disease progression and treatment response. Micro-CT-derived parameters, such as lung volume and tissue density, also complement terminal assessments like respiratory mechanics and histology, showing strong correlation with conventional endpoints (31–33).

Therefore, in this study, we aimed to longitudinally monitor pathological changes in the lungs of RSV-infected mice for up to day 28 post-infection using a combination of non-invasive imaging techniques and conventional *ex vivo* methods. Specifically, we integrated high-resolution *in vivo* micro-CT, optical tissue clearing of intact lungs with mosaic multiphoton and second-harmonic generation microscopy (MPM/SHGM), histopathological analysis of collagen deposition via Masson’s trichrome staining, and biochemical quantification of hydroxyproline content.

## Methods

### Animal model, virus infections and clinical parameters

RSV Long strain (ATCC, Manassas, VA, USA) was propagated in HEp-2 cells and purified via discontinuous sucrose gradient centrifugation. Viral stocks were titrated in plaque-forming units (PFU/mL) using a methylcellulose plaque assay, as previously described (34). 20-21-week-old female BALB/c mice used in this study were purchased from Jackson Laboratory (Bar Harbor, ME, USA). All mice were randomly subdivided in two groups: RSV and control. For infection, mice were anesthetized with a mixture of ketamine and xylazine, and infected intranasally (i.n.) with 50 μl of RSV diluted in phosphate buffered saline (PBS) at a dose of 5×10^6^ pfu or PBS, as control (25, 35–38). The animals were evaluated daily for weight loss, and by a standardized illness score throughout the experimental procedure.

### Micro-computed tomography acquisition protocol

Micro-computed tomography imaging was conducted to assess lung remodeling and fibrosis. Mice underwent serial scans at 7, 14, 21, and 28 days post-RSV infection. Scans were performed under isoflurane anesthesia with supplemental oxygen, while the mice breathed spontaneously. Each imaging session lasted approximately 20 minutes per animal. Whole-lung images were acquired using a Siemens Inveon CT/PET/SPECT small animal scanner, as previously described (33, 39). Images were acquired using the following parameters: 1000 ms (1 second) exposure time per projection, X-ray tube voltage of 70 kV, current of 500 µA, and an isotropic resolution of 107 µm. A full 360-degree rotation was performed with 520 projections. The scanning field of view measured 54.85 × 82.27 mm, and image reconstruction was done at a resolution of 512 × 512 × 768 voxels. Micro-CT scans were conducted using the Siemens Image Acquisition Workplace software.

### Image post-processing: lung segmentation protocols and analysis

Reconstructed datasets were analyzed using Siemens Image Research Workplace 4.2 software for image post-processing. Grey levels were converted to CT numbers (Hounsfield Units, HU) using a standard calibration scale, with -1,000 HU representing the density of air and 0 HU representing the density of water. CT-derived parameters, including tissue density histograms, total lung volume, and average lung density, were measured based on cross-sectional area.

### Lung optical clearing and MPM/SHGM imaging

At 7 and 28 days post-infection, whole intact lungs were collected for optical clearing and whole-organ depth-resolved imaging using multiphoton microscopy co-registered with second harmonic generation microscopy (MPM/SHGM), followed by 3D image rendering and quantitative analysis. Optical clearing (OC), image acquisition, and analysis were performed as previously described (40). Briefly, lungs from PBS- and RSV-infected mice were collected following cardiac perfusion with ice-cold PBS, followed by 4% formaldehyde. Lungs were then inflated via the trachea and post-fixed overnight in 4% formaldehyde at 4°C. After a brief PBS wash, tissues were dehydrated using a graded methanol series, followed by infusion with a benzyl alcohol/benzyl benzoate (BABB) solution for optical clearing. To eliminate air bubbles, glass containers containing the BABB-submerged tissues were placed in a vacuum chamber overnight.

Optically cleared lungs were mounted in an imaging chamber filled with BABB solution and imaged using multiphoton/second harmonic generation microscopy (MPM/SHGM). Imaging was performed with a Prairie Technologies Ultima IV nonlinear optical microscope (Bruker, Middleton, WI) equipped for both MPM and SHG contrast. A 4X, 0.16 N.A. air objective (UPLSAPO 4X, Olympus) was used, providing a 2.3 × 2.3 mm field of view and an 18 mm working distance. Excitation of autofluorescence for MPM and SHG was achieved using a femtosecond laser (Mai Tai, SpectraPhysics, Santa Clara, CA) tuned to 880 nm. MPM autofluorescence emission, originating from cellular and extracellular structures, was collected using a 500 nm long-pass filter, while SHG signals from fibrillar collagen were collected at 440 (50) nm. Z-stacks (5 µm z-interval) were obtained of the full depth of the lung (approximately 3-4 mm thickness) and image stack tiling was performed to obtain a mosaic of the entire lung. Tile stitching of obtained depth stacks was performed using ImageJ/FIJI (v1.23f). Three-dimensional renderings of mosaic acquisitions were performed using Imaris (Bitplane USA, Concord MA) software.

### Lung histology and scoring

On day 28 post-infection, all mice underwent final micro-CT imaging before being sacrificed. Lung tissues were collected for histopathological analysis. In situ, lungs were inflated via the trachea with 1 ml of 10% neutral buffered formalin, carefully excised, and immersed in 10% formalin for 24-48 hours prior to processing. The formalin-fixed lungs were then paraffin-embedded, sectioned at 5 μm thickness, and stained with Masson’s Trichrome to assess collagen deposition. Slides were digitized using the Aperio ImageScope Digital Slide Scanner (Leica Biosystems, Wetzlar, Germany), and the resulting files were saved in ScanScope Virtual Slide (.svs) format. To extract tagged image file format (TIFF) images from the .svs files, a custom macro was developed in ImageJ/FIJI (v1.23f). Fibrosis scoring was performed using a custom macro in ImageJ/FIJI. In brief, multichannel grayscale TIFF images were merged and converted to RGB format. The function ‘Threshold Color’ was used to create a mask of blue-labeled areas in the tissue. A region of interest (ROI) was created from the mask and applied to the original image to measure the area delineated in blue representing Masson’s trichrome stain. The same procedure was applied to the entire RBG color range to capture the total area of tissue. A ratio of area delineated in ‘blue’ to the area of the entire color range was calculated. To minimize regional bias, analysis was performed on the entire tissue section.

### Lung hydroxyproline content

Lung homogenates were used to quantify collagen content by measuring hydroxyproline (Hyp) levels using the Hydroxyproline Assay Kit (BioVision, Milpitas, CA), following the manufacturer’s instructions. Hyp concentration was determined through a colorimetric reaction between oxidized Hyp and 4-dimethylaminobenzaldehyde, producing a chromogenic product proportional to the Hyp content. Absorbance was measured at 560 nm, and Hyp concentrations were calculated using a standard curve generated from known concentrations of the provided hydroxyproline standard. Results were expressed as micrograms of hydroxyproline per milligram of lung tissue.

### Ethic statement

All experiments were conducted in accordance with the NIH Guide for the Care and Use of Laboratory Animals and were approved by the Institutional Animal Care and Use Committee (IACUC) at the University of Texas Medical Branch (UTMB) under protocol number 9001002. Mice were housed under pathogen-free conditions with free access to food and water. Euthanasia was performed via intraperitoneal injection of ketamine and xylazine, followed by exsanguination through the femoral vessels.

### Statistical analysis

Statistical analysis was performed using an unpaired t-test with Welch’s correction in GraphPad Prism version 5.02 (GraphPad Software, Inc., San Diego, CA, USA). A p-value of < 0.05 was considered statistically significant. Data are presented as mean ± standard deviation (SD) for each experimental group, unless otherwise specified.

## Results

### Micro-CT images and histogram of the lungs following RSV Infection

In this study, we used *in vivo* high-resolution micro-CT to assess the impact of RSV on airway remodeling by comparing the morphological features of RSV-infected mice with those of PBS-inoculated controls. Female BALB/c mice (20-21 weeks old) were intranasally inoculated with either PBS or RSV. Clinical disease progression was monitored through daily body weight measurements and standardized illness scoring (35). Compared to PBS-inoculated controls, RSV-infected mice exhibited significantly greater weight loss, reaching a peak of up to 21% by day 3 post-infection, followed by a gradual recovery to baseline body weight by day 28 (Fig. 1A). A significant increase in total illness scores was observed in RSV-infected mice compared to PBS controls during the first four days of infection (Fig. 1B). PBS-inoculated mice consistently maintained a healthy illness score of 0 throughout the study (data not shown).

**Fig. 1.**
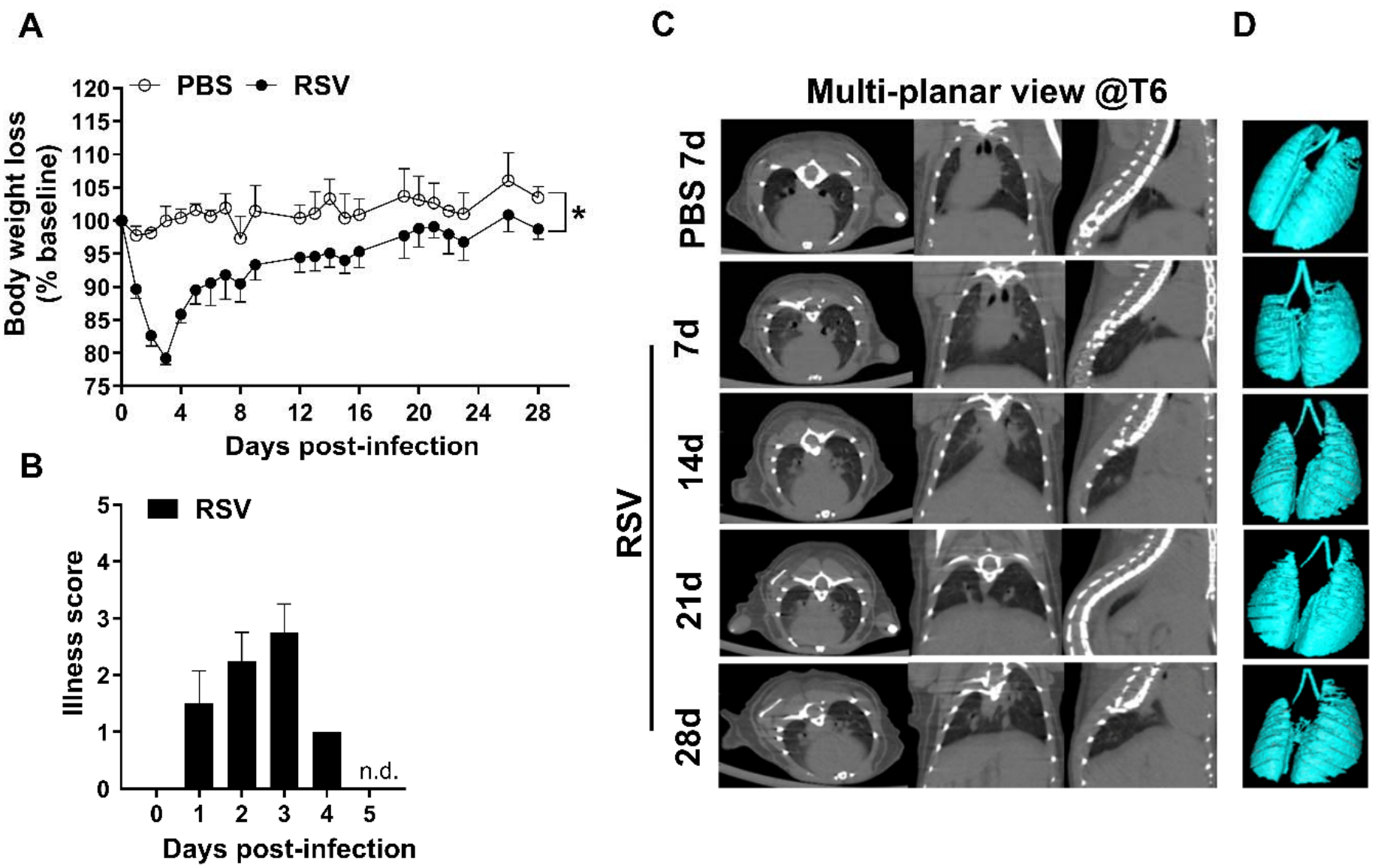
Serial micro-CT imaging from RSV infected mice. (**A, B**) Change in disease parameters, measured by body weight and illness score, were recorded over a period of 28 days after infection. Body weight was reported as percentage of baseline weight (day 0). Data show the mean ± SD. *p<0.05 when comparing RSV-infected to PBS mice, at 1 to 15 and 28 days after infection. **(C)** *In vivo* micro-CT imaging of a representative PBS and RSV-infected mice scanned weekly, from 7 to 28 days after infection. Multiplanar views at the level of thoracic vertebra T6. **(D)** Representative 3D lung reconstruction of micro-CT images from PBS and RSV-infected mice from the images obtained *in vivo* (Hounsfield units (HU) set in the range -1000 HU to - 400 HU. n=3-4 mice/group.

Micro-CT imaging was conducted on the same cohort of PBS- and RSV-infected mice over a 28-day period. To assess global lung changes during RSV infection, the following micro-CT-derived parameters were extracted: total lung volume (mm³), mean lung density (Hounsfield units, HU), and attenuation histograms within a defined region of interest (ROI) at the level of the sixth thoracic vertebra in axial view. Representative micro-CT images are shown for a PBS-inoculated mouse at day 7 and for an RSV-infected mouse at days 7, 14, 21, and 28 post-infection (Fig. 1C). RSV-infected lungs displayed increased areas of pulmonary consolidation over time, whereas lungs from PBS-inoculated mice appeared clear and normal. Corresponding three-dimensional (3D) lung renderings of PBS- and RSV-infected mice at various time points are shown in Fig. 1D. The 3D reconstructions of RSV-infected lungs revealed progressive loss of airspace in both lobes, beginning at day 7 and persisting through day 28 post-infection.

For lung density analysis using micro-CT, histograms provide a robust method for visualizing and quantifying differences in HU. Shifts in density histogram curves were used to distinguish between normal (PBS-inoculated) and RSV-infected lungs. CT images from all animals in each group and at each time point were used to generate the histograms shown in Fig. 2A. Each pixel in the CT images corresponds to a specific tissue density, represented as a Hounsfield unit. Reconstructed images were calibrated using standard references, with air set at −1000 HU and water at 0 HU. A HU range of −1000 to +200 was applied to assess pixel distribution within the selected regions of interest. Density histograms were plotted as the frequency of occurrence (number of pixels) within each density bin, using 100 equal-width bins.

**Fig. 2.**
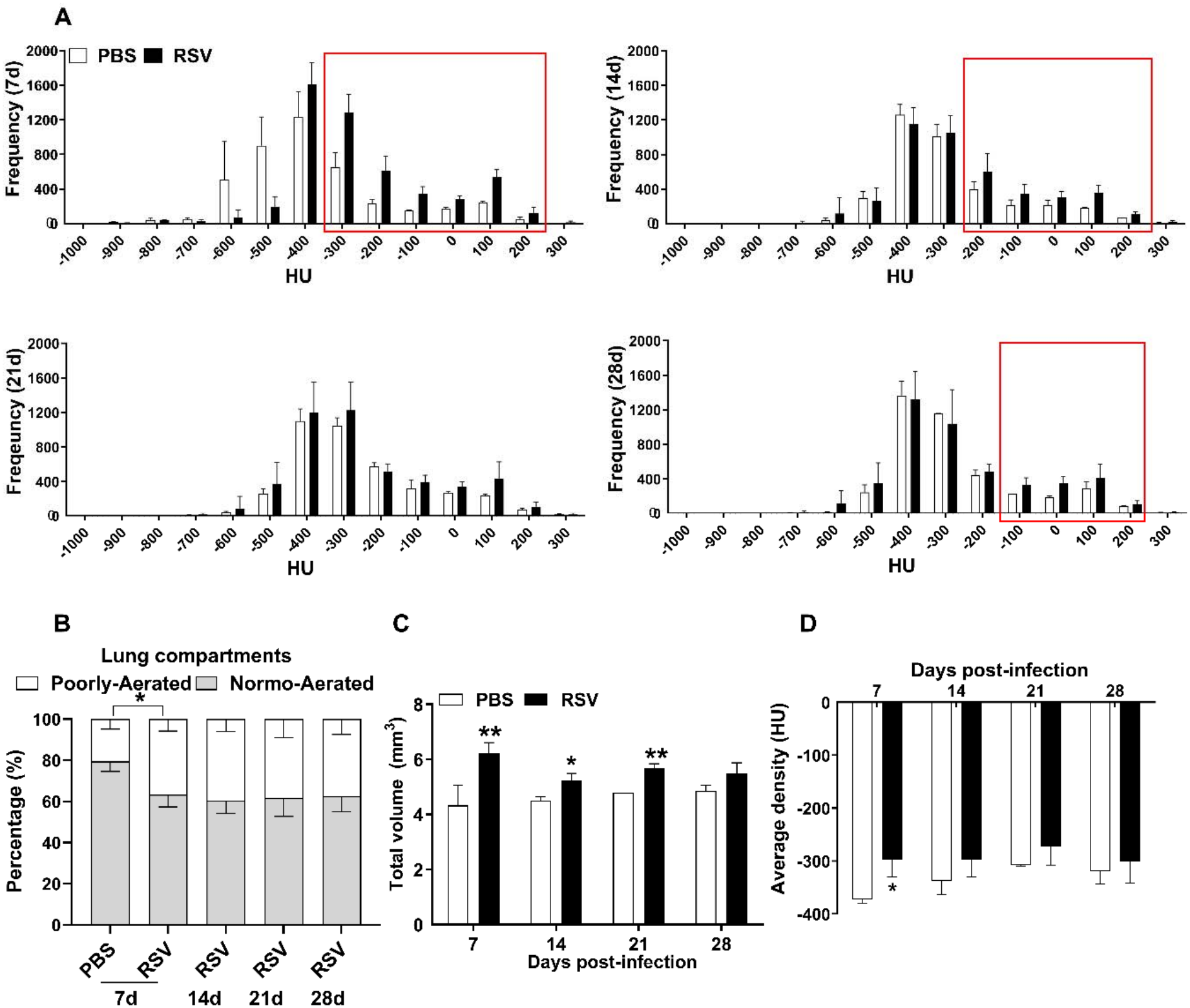
Longitudinal micro-CT analysis. **(A)** Histograms (frequency plots) of the extracted data from the lungs selected at the region of interest. The frequency of spatial occurrence of each CT number *vs.* the absolute HU values (divided in 100 bins) is presented for each time point. Differences in frequency numbers in the lung between PBS and RSV-infected mice (red quadrant). HU values on the x-axis, frequency on the y-axis. **(B)** Lung compartments quantification over a 4-week period in PBS and RSV-infected mice. Lung aeration degrees expressed as percentage of normo-([−900, −300] HU) and poorly-aerated ([−299, 200] HU) regions. Data for PBS inoculated mice are shown at day 7 only. **(C, D)** RSV infected mice have a significant increase in total lung volume **(C)**, and average lung density (**D)**. Data show the mean ± SD (n=3-4 mice/group). HU = Hounsfield units.*p<0.05, **p<0.01 RSV-infected *vs.* PBS mice.

Histogram-based analysis of RSV-infected mice revealed a rightward shift in the peak starting at day 7, which persisted through days 14 and 28 post-infection. This shift indicates an overall increase in HU attenuation values, reflecting a greater number of pixels corresponding to denser lung tissue compared to PBS-inoculated controls (Fig. 2A).

Another parameter, the lung compartment defined by CT number, was used as an indicator of pulmonary consolidation and was quantified longitudinally for each group. It is important to note that the HU thresholds used to define lung compartments can vary between studies and investigators (41–43). To differentiate between normal and poorly aerated lung regions, HU thresholds were applied: −900 to −300 HU for normally aerated tissue and −299 to +200 HU for poorly aerated tissue. In RSV-infected mice, the percentage of poorly aerated lung tissue increased to 38%, while normally aerated tissue decreased to 62% by day 7 post-infection, with these values remaining relatively similar through day 28 (Fig. 2B). In contrast, PBS-inoculated mice exhibited predominantly normally aerated lungs, with 79% of lung tissue falling within the normo-aerated range at day 7.

As shown in Fig. 2C, micro-CT analysis of mouse lungs revealed a significant increase in total lung volume in RSV-infected mice as early as day 7 post-infection, which persisted through day 28 compared to PBS controls. A positive correlation was observed between total lung volume and mean lung density. Mean lung density, a micro-CT marker of lung changes, reflected the trend of total lung volume, indicating an overall increase in lung density following RSV infection (Fig. 2D). However, the difference in lung density between RSV-infected and PBS mice reached statistical significance only at day 7 post-infection (p < 0.05) and not at other time points.

Collectively, these data demonstrate that RSV infection induces prolonged airway remodeling in mice, as evidenced by micro-CT imaging, histogram analyses showing increased pixel distribution, and elevated lung tissue density and total volume-changes indicative of collagen deposition and increased lung rigidity.

### Collagen visualization and quantification to assess the extent of lung injury induced by RSV

To further investigate long-term RSV-induced lung injury and correlate these findings with micro-CT observations, we employed a lung optical clearing technique combined with large-scale, high-resolution imaging using multiphoton microscopy and second harmonic generation microscopy. This approach rendered entire murine lungs optically transparent to imaging wavelengths, enabling full-organ microscopic visualization and quantification of lung structure, including specific contrast for fibrillar collagen (COL) with MPM/SHGM (33, 40). In this study, lung structure was visualized using tissue autofluorescence captured by MPM, while SHGM provided a specific three-dimensional representation of collagen deposition throughout the entire lung. Volumetric acquisition of whole lungs via MPM/SHGM eliminated the bias associated with tissue sectioning in traditional histology, enabling accurate 3D spatial mapping of lung architecture. At 7 and 28 days post-infection, whole lungs from PBS- and RSV-infected mice were harvested and immediately processed for optical clearing, followed by MPM/SHGM imaging, 3D reconstruction, and quantitative analysis. Volumetric (3D) reconstructions of lungs from PBS controls (Fig. 3 A, B, E, and F) and RSV-infected mice (Fig. 3 C, D, G, and H) revealed widespread differences in COL deposition between the groups at both time points.

**Fig. 3.**
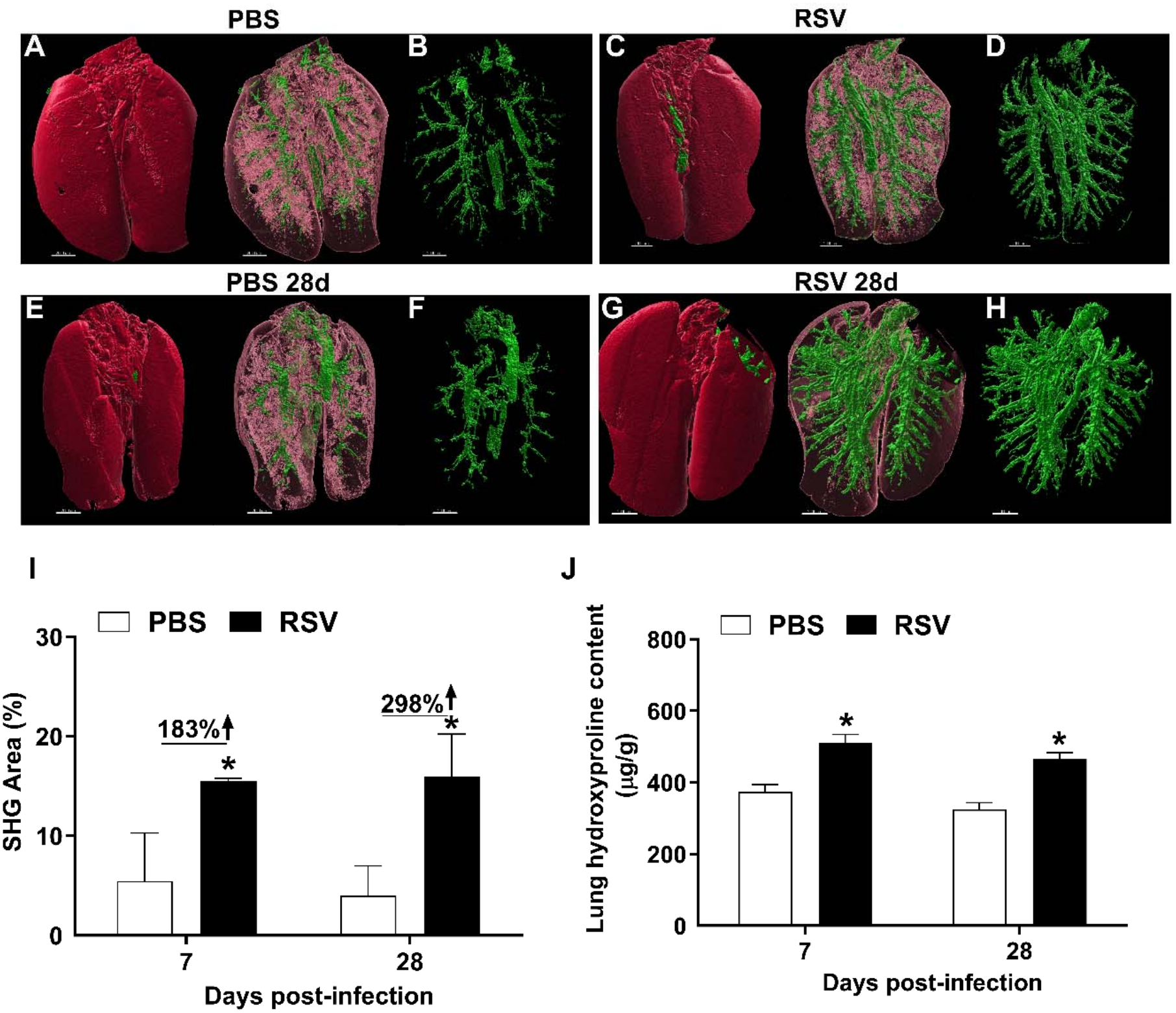
Visualization and quantification of whole lung collagen deposition induced by RSV. Whole lungs from RSV-infected and PBS mice were collected at days 7 and 28 after infection and processed for optical clearing and MPM/SHGM imaging. Representative 3D MPM/SHGM reconstructions are shown. PBS **(A, E)** and RSV **(C, G)**. 3D MPM/SHGM coronal views of intact lungs. MPM autofluorescence is shown in red and fibrillar collagen SHG is shown in green. Representative 3D rendering of whole lung collagen network in PBS **(B, F)** and RSV **(D, H)** infected lungs. Scale bar: 2000 µm. **(I)** Quantification of whole lung collagen distribution. **(J)** Hydroxyproline content, an indicator of collagen deposition, was measured at 7 and 28 days after infection. Data show the mean ± SD (n=2-3 mice/group). *p<0.05 RSV-infected *vs.* PBS mice.

In the co-registered MPM/SHGM images, red (MPM) indicates lung tissue autofluorescence primarily from cellular structures and some extracellular components, outlining lung tissue and airway architecture (with airways appearing black due to the absence of fluorescence in the lumen), while green (SHG) highlights the distribution of COL throughout the lung (Fig. 3 A, C, E, and G). Single green channel (SHGM) volumes (Fig. 3 B, D, F, and H) illustrate the extent of COL deposition in both PBS and RSV groups. At days 7 and 28 post-infection, RSV-infected lungs exhibit a significantly increased SHG signal throughout both lobes compared to PBS-treated mice with similar MPM imaging (Fig. 3 D, H vs. Fig. 3 B, F).

To quantitatively assess fibrillar collagen deposition in RSV-infected mice, the total collagen content was measured by calculating the volume occupied by SHG signal within the whole lung and normalizing it to the total lung volume determined from the MPM signal, as previously described (40).

As illustrated in Fig. 3I, quantitative analysis of total collagen distribution in the lungs revealed a significant increase in COL deposition in RSV-infected mice compared to PBS-treated control animals (p < 0.05). Specifically, the whole lung collagen content rose markedly from 5.4% in PBS controls to 15.5% in RSV-infected mice at day 7 post-infection, representing an approximate 183% increase. This elevated level of collagen persisted over time, with collagen content measuring 15.9% in RSV-infected lungs at day 28 post-infection, compared to only 4% in PBS controls-indicating a nearly 298% increase. These findings demonstrate sustained collagen accumulation after RSV infection, indicating ongoing fibrotic remodeling that may impair lung function during infection and recovery. Representative animated videos showing the collagen deposition in the lungs from RSV and PBS inoculated mice at both time points post-infection are included in the online supplement (videos 1 to 4).

Hydroxyproline, a major component of collagen, was measured in the lungs of PBS- and RSV-infected mice to correlate with the MPM/SHGM findings. The results showed that total lung hydroxyproline content peaked at day 7 post-RSV infection and remained elevated at day 28 compared to PBS controls (p < 0.05, Fig. 3J).

Furthermore, the collagen distribution observed in MPM/SHGM micrographs and micro-CT images was confirmed by histological analysis using Masson’s trichrome (MT) staining on lung tissue sections from corresponding regions of PBS- and RSV-infected mice at day 28 post-infection. Light microscopy revealed that the area of collagen deposition in the RSV group was significantly larger than in the PBS group, as indicated by the increased intensity of blue staining in the MT sections (p < 0.05, Fig. 4A and B; collagen shown in blue). The percentage increase in collagen deposition measured by histology (∼277%, Fig. 4C) closely matched that quantified by MPM/SHGM (∼298%, Fig. 3I) in RSV-infected lungs compared to PBS controls.

**Fig. 4.**
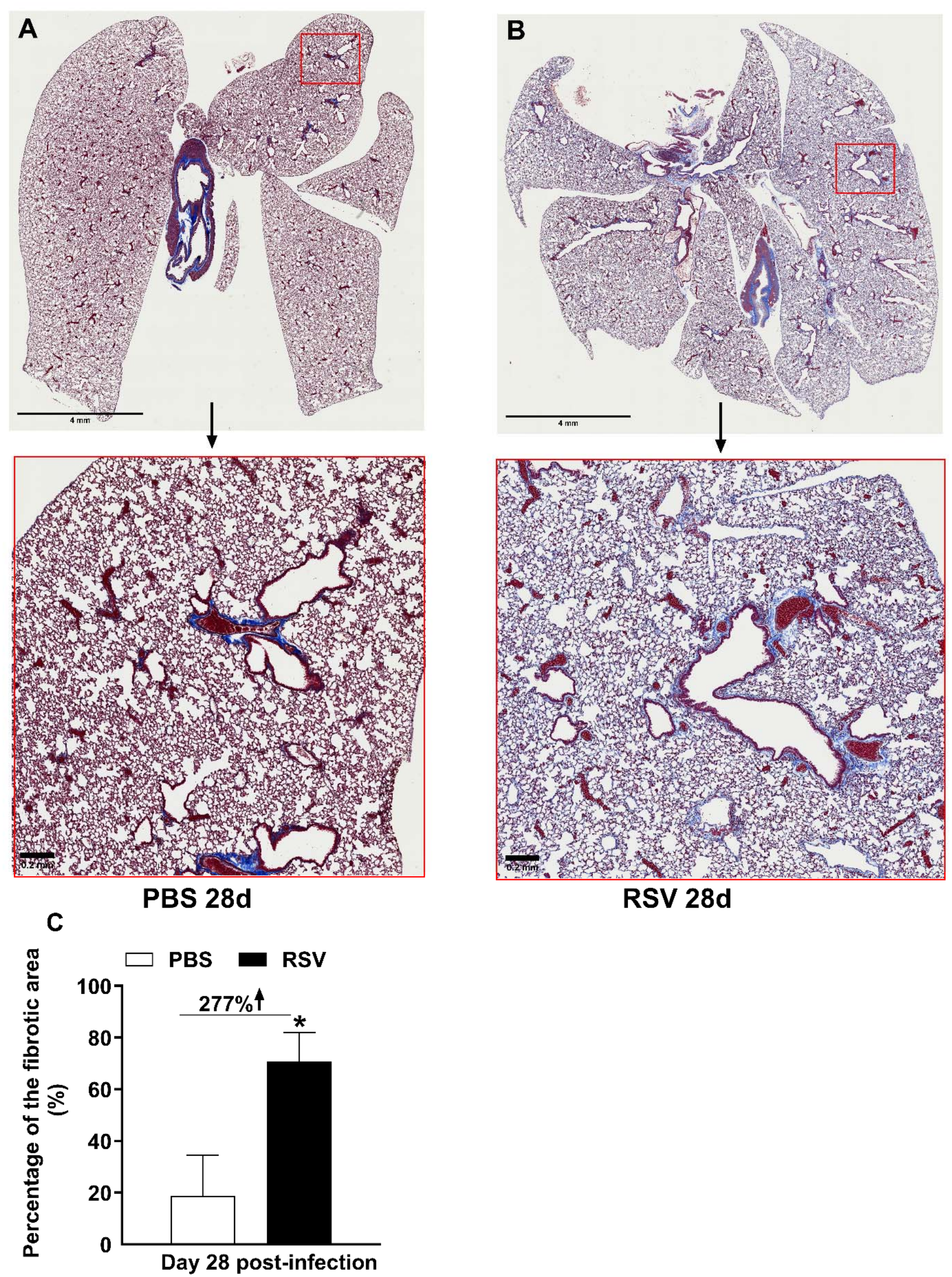
Histological assessment by Masson’s trichrome staining for collagen deposition. **(A, B)** Pathological changes of lung MT staining sections. MT stained images showing differences between the two groups at day 28 after infection (scale bar: 4 mm for whole lung). The squares indicate the selected zone with higher magnification (×20, with scale bar 200 µm). **(C)** Fibrotic score analysis of lung sections on day 28 after infection. The fibrotic area is presented as a percentage. Data show the mean ± SD (n=4 mice/group). *p<0.05 RSV-infected *vs.* PBS mice.

In summary, ex vivo quantification of MPM/SHGM imaging, Masson’s trichrome histological analysis, and hydroxyproline content measurements consistently support the micro-CT findings, demonstrating sustained collagen accumulation in the lungs of RSV-infected mice, consistent with the development of pulmonary fibrosis.

## Discussion

To our knowledge, this study provides the first whole-organ, three-dimensional characterization of respiratory syncytial virus-induced collagen deposition and long-term pulmonary remodeling in BALB/c mice. By combining longitudinal *in vivo* imaging with ex *vivo* structural and biochemical analyses, we tracked the progression of fibrotic alterations following RSV infection. Specifically, we used high-resolution micro-computed tomography to serially monitor the same animals over time, reducing inter-animal variability and capturing dynamic changes in tissue density distributions, total lung volume, and mean lung density during disease progression and recovery.

To validate and expand upon these micro-CT findings, we performed Masson’s trichrome staining on lung tissue sections to evaluate the spatial distribution and morphology of collagen accumulation. In addition, we integrated optical tissue clearing with multiphoton microscopy and label-free second-harmonic generation imaging to map and quantify fibrillar collagen networks across the intact murine lung while preserving native tissue architecture. Together, these complementary imaging and histological approaches establish a multimodal framework for evaluating post-viral pulmonary fibrosis in preclinical models and testing future antifibrotic therapies.

The laboratory-adapted RSV strains A2 and Long are widely employed in preclinical animal models to investigate viral pathogenesis and host immune responses (35, 36, 38, 44). These strains provide well-established and reproducible models for examining viral replication, disease progression, and the efficacy of potential therapeutic interventions in vivo (36, 37). In murine models of RSV infection, body weight changes and clinical illness scores are commonly used as quantitative indicators of disease severity. Our previous studies demonstrated that infection with the RSV Long strain induces an early and pronounced reduction in body weight, with the greatest decline generally occurring between days 2 and 3 post-inoculation (35). In agreement with these observations, BALB/c mice intranasally infected with RSV Long strain in the present study exhibited a comparable pattern of weight loss. Specifically, RSV-infected mice showed a statistically significant decrease in body weight by day 3 post-infection compared with PBS-treated controls. Thereafter, body weight gradually increased, indicating progressive recovery from the acute phase of infection. By day 28 post-infection, the infected mice had regained approximately 98% of their initial body weight, suggesting substantial resolution of the acute clinical manifestations of RSV infection.

Micro-computed tomography is a well-established imaging techinique in pulmonary research, offering a noninvasive approach for evaluating and longitudinally monitoring structural changes and airway remodeling in various animal models. Its applications include models of lipopolysaccharide (LPS)-induced lung injury (45), cigarette smoke exposure (46), asthma (47), silicosis (48), viral infection such as RSV (25), influenza (49), SARS-CoV-2 (50), as well as bleomycin-induced pulmonary fibrosis, one of the most widely used experimental models of lung fibrosis (32, 51–53).

In the present study, longitudinal micro-CT imaging demonstrated progressive and time-dependent alterations in pulmonary architecture following RSV infection. Representative transverse lung sections acquired between days 7 and 28 post-infection revealed distinct regions of pulmonary consolidation. These abnormalities were most prominent during the early stages of infection but remained detectable through day 28, suggesting persistent structural changes in the lungs. To further characterize these alterations, we conducted quantitative histogram-based analysis of micro-CT images using previously established approaches (25, 33, 46, 54–56). This methodology enabled the evaluation of pulmonary aeration based on tissue density distributions and provided a quantitative means of monitoring RSV-associated lung abnormalities over time. Consistent with our previous findings (25), histogram analysis revealed a progressive rightward shift in the density peak, accompanied by an expansion of the right-sided tail, in RSV-infected mice beginning at day 7 post-infection. These changes remained evident at days 14 and 28, indicating persistent alterations in lung tissue density compared with PBS-treated control animals. Collectively, these observations suggest that RSV infection results in sustained changes in pulmonary tissue density that extend beyond the acute phase of infection.

Beyond histogram-based assessment, total lung volume and mean lung density are important quantitative micro-CT parameters commonly used to evaluate pulmonary abnormalities in experimental models of lung disease (25, 56). In our study, RSV-infected mice exhibited a significant increase in total lung volume at days 7, 14, and 21 post-infection, with elevated values persisting through day 28 compared with PBS-treated controls. In contrast, mean lung density was significantly increased only at day 7 post-infection. Although density values remained higher in RSV-infected mice at subsequent time points, these differences did not reach statistical significance compared with controls.

An additional approach for quantifying pulmonary abnormalities involves analyzing the frequency distribution of computed tomography (CT) attenuation values, expressed in Hounsfield units, across the lung. This method allows lung regions with different degrees of aeration to be distinguished according to their respective HU values, thereby differentiating normally aerated tissue from poorly aerated and non-aerated regions. To our knowledge, the HU thresholds used to classify these compartments vary considerably among published studies, depending on the animal species, experimental conditions, and underlying disease model. In clinical research, Gattinoni et al. established a widely recognized classification system based on CT attenuation thresholds, distinguishing four categories of lung aeration: hyperinflated, normally aerated, poorly aerated (hypo-aerated), and non-aerated regions (57).

Similar HU-based classification approaches have subsequently been adapted for preclinical investigations in rodent models. For instance, in a bleomycin-induced mouse model of pulmonary fibrosis, Ferrini et al. used attenuation ranges of −860 to −435 HU for normally aerated lung tissue and −435 to −121 HU for hypo-aerated regions (58). More recently, refined three-compartment segmentation strategies have been applied in bleomycin-treated mice to characterize fibrosis, categorizing tissue as normally aerated tissue (−860 to −435 HU), hypo-aerated tissue (−435 to −121 HU) and non-aerated (−121 to +121 HU) (41, 54, 59). In contrast, other studies have adopted a simplified two-compartment classification without establishing a distinct threshold for non-aerated tissue, generally defining normally aerated tissue as −900 to −500 HU and poorly aerated tissue as −500 to −100 HU (42, 43). Following a similar approach, in our previous study of RSV-induced lung injury in Nrf2-deficient and wild-type mice, we defined normally aerated regions as −900 to −400 HU and poorly aerated regions as −399 to +100 HU (25).

Building on this framework and based on the observed differences in lung density histograms, we established two HU-based compartments to quantify pulmonary aeration: (1) normally aerated lung tissue (−900 to −300 HU) and (2) poorly aerated lung tissue (−299 to +200 HU). Using these criteria, we observed a marked increase in poorly aerated lung regions in RSV-infected mice beginning at day 7 post-infection, with these abnormalities persisting throughout the observation period. These results align with our previous findings, which identified the accumulation of poorly aerated lung tissue as a reliable imaging marker of RSV-induced pulmonary injury (25). Collectively, quantitative analysis of CT-derived parameters and HU-based lung segmentation provides a valuable noninvasive approach for longitudinally monitoring pulmonary disease progression in mice from the early to late stages of RSV infection (days 7-28 post-infection).

The persistence of poorly aerated lung regions in RSV-infected mice suggests ongoing tissue remodeling and potential fibrotic progression. Pulmonary fibrosis is driven by the excessive accumulation of extracellular matrix (ECM) components (including collagen, elastin, proteoglycans, and glycoproteins) regulated by matrix metalloproteinases (MMPs) and their tissue inhibitors (TIMPs) (60–63). Several techniques are available to quantify and visualize collagen, from biochemical and analytical methods (such as hydroxyproline assays and mass spectrometry) to histological staining, immunohistochemistry, electron microscopy, and second-harmonic generation microscopy combined with tissue clearing (64). While these approaches offer varying degrees of resolution and specificity, optical tissue clearing methods, such as CUBIC (65), BABB (40), and CLARITY (66), reduce light scattering by matching tissue refractive indices, enabling deep 3D imaging of intact organs without mechanical sectioning. Although, previous studies combined clearing with 3D microscopy to map acute RSV infection in the mouse nasal cavity (67), and lungs (68) at 2-4 days post-inoculation, they did not evaluate longer-term structural remodeling. Because SHG provides label-free, high-specificity visualization of fibrillar collagen networks (64, 69–71), it has been used to quantify extracellular matrix remodeling in human pulmonary fibrosis (72–74) as well as mouse models of fibrosis, including those induced by in utero e-cigarette aerosol exposure (75) or poly(I:C) (33, 39, 40). Building on these approaches to better characterize lung injury progression and validate our micro-CT findings, we conducted a 28-day time-course study following RSV infection, collecting lung tissues at days 7 and 28 for optical clearing and label-free MPM/SHGM imaging. To our knowledge, this is the first study to visualize and quantify fibrillar collagen across intact lungs of RSV-infected mice from early (day 7) to late (day 28) stages. Volumetric analysis revealed significantly greater fibrillar collagen deposition in RSV-infected lungs than in PBS controls at both time points, demonstrating that collagen accumulation persists following RSV infection. Because SHG signals arise intrinsically from fibrillar collagen, this approach avoided exogenous labeling artifacts. Furthermore, our rapid, one-day PFA, graded methanol, and BABB workflow (40) minimized tissue shrinkage compared with longer clearing protocols (66, 76, 77). To complement these 3D volumetric measurements, we also evaluated conventional histological sections. Histological staining remains an accessible approach for assessing pulmonary fibrosis (32, 39–41, 43, 78–85). While the Ashcroft scale is well established for semiquantitative fibrosis grading (21, 86), including in viral lung injury such as COVID-19-associated acute respiratory distress syndrome (17), automated digital image analysis offers greater sensitivity and objectivity for quantifying collagen deposition (87). In particular, Masson’s trichrome staining is commonly used to evaluate pulmonary collagen accumulation in mouse models, with previous studies demonstrating progressive fibrosis following LPS exposure (88), H5N1 infection (89), and RSV or SARS-CoV-2 infection (25, 90). Here, we used automated digital analysis of Masson’s trichrome stained lung sections to validate our MPM/SHGM findings. Histological analysis revealed significantly increased collagen deposition in RSV-infected mice at day 28 post-infection compared with PBS-treated controls, aligning with our label-free imaging results and providing further evidence of RSV-induced pulmonary fibrosis.

To biochemically quantify total collagen content, we measured hydroxyproline levels in lung tissues from PBS-treated and RSV-infected mice. As a major amino acid found almost exclusively in collagen, Hyp is widely established as a reliable quantitative indicator of pulmonary collagen accumulation and fibrosis (64, 91, 92). Although, various analytical methods, including colorimetric assays, high-performance liquid chromatography (HPLC), and liquid chromatography-mass spectrometry (LC-MS) can quantify Hyp in plasma, urine, and tissues (33, 89, 93–98). Using a colorimetric assay, we found that Hyp content in lung homogenates was significantly elevated in RSV-infected mice at day 7 post-infection compared to controls and remained significantly higher at day 28. These changes in Hyp levels corroborate both our histological and MPM/SHGM findings, confirming persistent collagen deposition and the development of lung fibrosis following RSV infection.

This study establishes a comprehensive multimodal framework for evaluating post-viral pulmonary fibrosis. By pairing longitudinal, non-invasive micro-CT imaging with 3D MPM/SHGM visualization of optically cleared intact murine lungs, we capture both the progression of RSV-induced pulmonary disease and the spatial extent of fibrotic remodeling. These advanced imaging readouts are directly corroborated by standard histological and biochemical hydroxyproline analyses, offering a robust platform for preclinical respiratory research.

## Contributions

R.P.G., and T.I. conceived and designed research. T.I., L.F.O., I.P., and P.V. performed the experiments, analyzed the data and prepared figures. M.M. contributed and supervised micro-CT studies. H.L.S. performed pathology studies. G.V. contributed, supervised the MPM/SHGM and pathology studies. A.C. provided support for the study. T.I., M.M., G.V., and R.P.G., interpreted results of experiments. T.I. drafted manuscript. T.I. and R.P.G. edited and revised manuscript. T.I., L.F.O., I.P., P.V., M.M., H.L.S, G.V., A.C., and R.P.G. approved final version of manuscript.

## Acknowledgments

The authors thank Chao Hong for viral pools preparation, and animal resources staff at the University of Texas Medical Branch, Galveston, TX, for their assistance with animal care.

Figures were created with GraphPad software with an institutional license provided by UTMB.

## Ethics declarations

### Competing interests

The authors declare no competing interests. Ethical approval

All procedures involving mice in this study were performed in accordance with the recommendations in the Guide for the Care and Use of Laboratory Animals of the National Institutes of Health. The Institutional Animal Care and Use Committee (IACUC) of the University of Texas Medical Branch at Galveston approved the animal study protocol (IACUC #9001002) used in these studies.

### AI Disclosure

During the preparation of this manuscript, the authors used ChatGPT-4 to improve the readability, language, and grammar of the text. The authors reviewed and edited the output as needed and take full responsibility for the accuracy, integrity, and final content of the publication.

### Electronic supplementary material

The uncompressed videos are accessible from this article’s supplementary material page.

**Video supplement 1**. Representative video animation showing the collagen deposition in the lung of PBS inoculated mouse at day 7 after infection.

**Video supplement 2**. Representative video animation showing the collagen deposition in the lung of RSV inoculated mouse at day 7 after infection.

**Video supplement 3**. Representative video animation showing the collagen deposition in the lung of PBS inoculated mouse at day 28 after infection.

**Video supplement 4**. Representative video animation showing the collagen deposition in the lung of RSV inoculated mouse at day 28 after infection.

## Abbreviations

BABB: Benzyl alcohol/benzyl benzoate
CLARTY: Clear Lipid-exchanged Acrylamide-hybridized Rigid Imaging/Immunostaining/In situ hybridization-compatible Tissue-hYdrogel
CUBIC: Clear, Unobstructed Brain/Body Imaging Cocktails and Computational analysis
HU: Hounsfield Units
Hyp: Hydroxyproline
micro-CT: Micro-computed tomography
MPM: multiphoton microscopy
RSV: Respiratory Syncytial Virus
SHGM: Second harmonic generation microscopy

